# A modular cell-free biocatalytic platform for aldehyde insect pheromone production

**DOI:** 10.64898/2026.12.13.773195

**Authors:** Huanhuan Jin, Mengyu Liu, Yujie Jin, Panpan He, Baojian Ding, Jianping Wu, Jean-Marc Lassance, Honglei Wang, Christer Löfstedt

## Abstract

Many moth sex pheromones include long-chain (C10-C18) aliphatic aldehydes, which are valuable semiochemicals for integrated pest management. Yet, their sustainable production remains a major challenge. Intracellular biosynthesis is limited by the inherent cytotoxicity of aldehydes and over-reduction by endogenous enzymes, whereas platforms producing carboxylic acid precursors still require a separate chemical reduction step. Herein, we developed a cell-free biocatalytic platform that decouples aldehyde production from cellular constraints. We employed a carboxylic acid reductase from *Segniliparus rotundus* DSM 44985 (*Sr*CAR) for the direct reduction of long-chain unsaturated fatty acids into pheromone aldehydes. Through optimization of cofactor supply and implementation of a biphasic in situ product removal system, C12-C18 fatty acids were converted to aldehydes with strongly substrate-dependent yields, reaching >99% for the best-performing substrate. Preparative-scale biotransformations of (*Z*)-9-tetradecenoic and (*Z*)-11-hexadecenoic acid afforded the corresponding pheromone aldehydes in isolated yields of 74% and 31%, respectively. Importantly, the platform directly converted fatty acid mixtures derived from engineered *Camelina sativa* seed oil, with or without prior enrichment of the target fatty acid precursor. These results demonstrate the compatibility of cell-free biocatalysis with renewable plant-derived lipid feedstocks and establish a downstream module for plant-based pheromone biomanufacturing under mild reaction conditions.

## Introduction

Lepidopteran pests rank among the most destructive insect groups threatening global agricultural and forestry production.^[1, 2]^ Among the environmentally benign alternatives to conventional insecticides, mating disruption and mass trapping based on insect sex pheromones have emerged as highly effective strategies for integrated pest management. Among lepidopteran sex pheromones, unsaturated C10–C18 aliphatic compounds with acetate, alcohol and aldehyde functional groups constitute one of the most widespread classes of semiochemicals and are used by numerous economically important pest species (Figure 1).^[3]^ These compounds are found in various mixtures exhibiting exceptional species-specificity, negligible ecotoxicity, and potent bioactivity at trace concentrations, positioning them as highly promising tools for green pest management and field population monitoring.^[4-6]^

**Figure 1.**
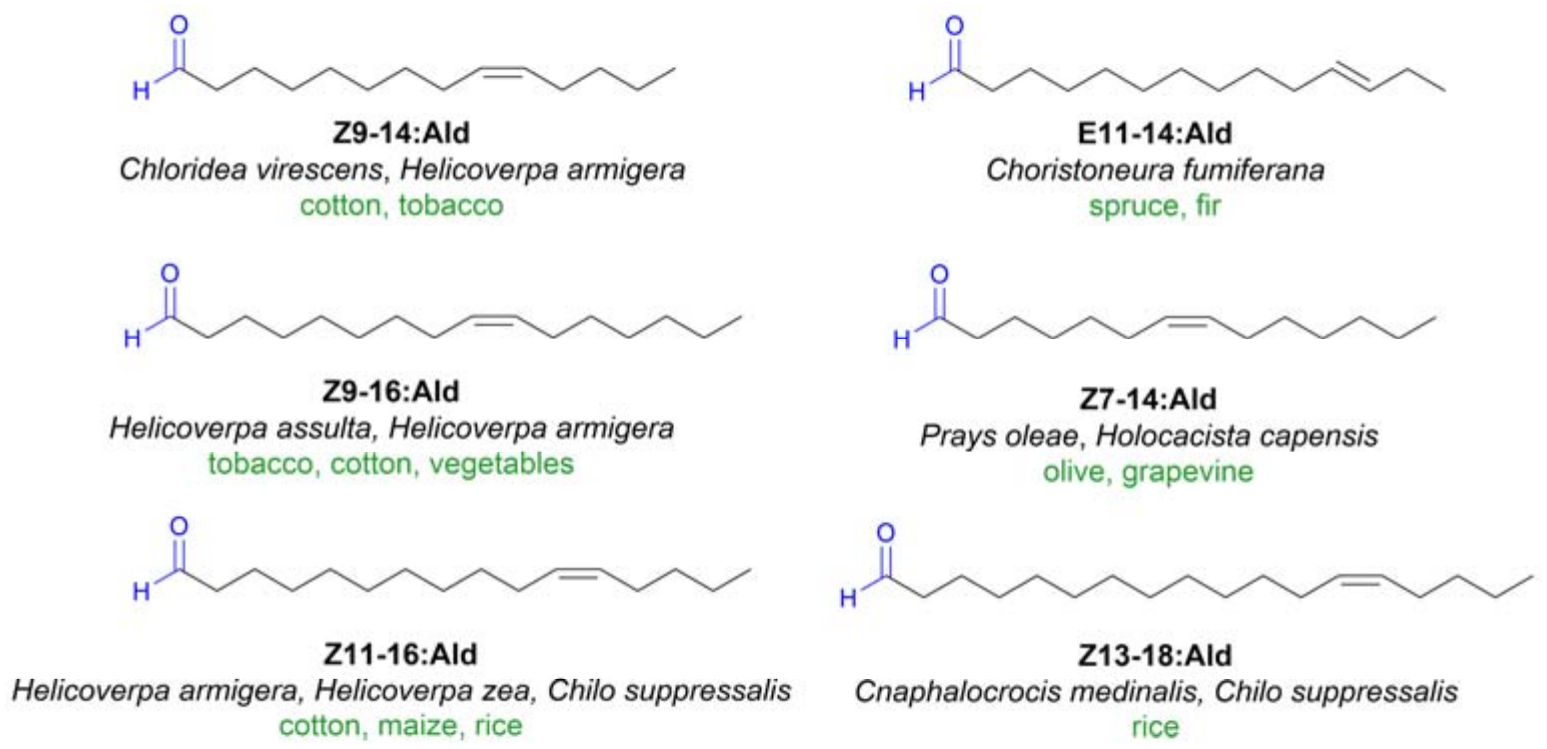
Representative long-chain aliphatic aldehyde accurring as sex pheromone components of moth pests of agricultural and forestry importance. Examples of species using each compound as a sex pheromone component are indicated. Compounds are abbreviated as Z/E[double-bond position]-[total carbon number]:[functional group] (e.g., Z9-14:COOH = (*Z*)-9-tetradecenoic acid; Z11-16:Ald = (*Z*)-11-hexadecenal). See reference 3 for details.

Recent advances in metabolic engineering have enabled microbial^[7]^ and plant-based^[8]^ bioproduction of numerous moth pheromone components and, especially, their fatty acid precursors. Compared with conventional chemical synthesis methods,^[9-12]^ methods building on synthetic biology offer a more sustainable and environmentally-friendly alternative for preparing insect sex pheromone components or their precursors through the engineering of suitable host organisms. For instance, by exploiting the endogenous fatty acid metabolic pathway of yeast, microbial biosynthesis has been achieved through heterologous expression of key enzymes (e.g., desaturases and reductases), enhancement of fatty acid precursor supply, and optimization of carbon flux, yielding compounds including (*Z*)-11-hexadecenol,^[13]^ and (*Z*)-11-hexadecenal,^[14]^ among others.^[15-17]^ In parallel, plant-based production platforms have also emerged as promising biofactories,^[18-20]^ because they accumulate large quantities of pheromone precursors directly in seed oil, providing a renewable feedstock for large scale production. In *Camelina sativa*, seed oil fatty acids can account for up to 40% of fresh seed mass and the plants can be genetically modified to produce, for example, (*Z*)-11-hexadecenoic acid and related derivatives in seed oil, further validating the feasibility of moth sex pheromone bioproduction at a commercial scale.^[8]^

Despite these advances, biological production of aldehyde pheromones such as (*Z*)-11-hexadecenal (Z11-16:Ald) and (*Z*)-9-tetradecenal (Z9-14:Ald) remains a major challenge.^[14]^ Intracellular accumulation of aldehydes is limited by their intrinsic cytotoxicity and by endogenous reductases that further convert them into fatty alcohols. Consequently, most current production platforms terminate at the fatty acid or fatty alcohol stages, requiring an additional chemical conversion to obtain the target aldehydes. Chemical reduction methods provide an effective route to aldehyde pheromones but reliance on stoichiometric reducing agents, transition-metal catalysts and multistep procedures interrupts an otherwise biological production process, therefore reducing the overall sustainability.^[14]^ Therefore, the development of efficient biocatalytic platforms for converting fatty acid precursors into aldehyde pheromones represents an important challenge.

An attractive solution to this problem would be a cell-free biocatalytic module capable of directly converting renewable fatty acid precursors into aldehyde pheromones, thereby bridging the remaining gap between upstream metabolic engineering and downstream pheromone production. Among the enzymes capable of reducing free carboxylic acids directly to aldehydes, carboxylic acid reductases (CARs) are particularly attractive because they directly accept free carboxylic acids without separate prior substrate activation step.^[21]^ CARs catalyze the ATP- and NADPH-dependent reduction of carboxylic acids to aldehydes and therefore represent attractive candidates for this transformation. In addition, CARs have been successfully applied in the biosynthesis of aromatic aldehydes such as vanillin.^[22-24]^ However, their application to long-chain unsaturated fatty acids have remained largely unexplored,^[21]^ and their activity toward these hydrophobic substrates is often limited by poor substrate accessibility and steric constraints within the active site, hindering efficient aldehyde pheromone production.

Building on recent advances in the production of pheromone fatty acid precursors in *Camelina* seed oil, we reasoned that an in vitro CAR-based biocatalytic platform could circumvent the limitations of whole-cell aldehyde production while replacing the final chemical reduction step with a greener enzymatic alternative. Here, we describe a cell-free CAR-based platform for the direct conversion of long-chain fatty acid precursors to aldehyde-type pheromones (Scheme 1). By combining enzyme screening with biphasic in situ product removal (ISPR) and cofactor optimization, we established an efficient downstream biocatalytic module that is compatible with renewable lipid feedstocks, thereby bridging upstream metabolic engineering and downstream aldehyde pheromone production.

**Scheme 1.**
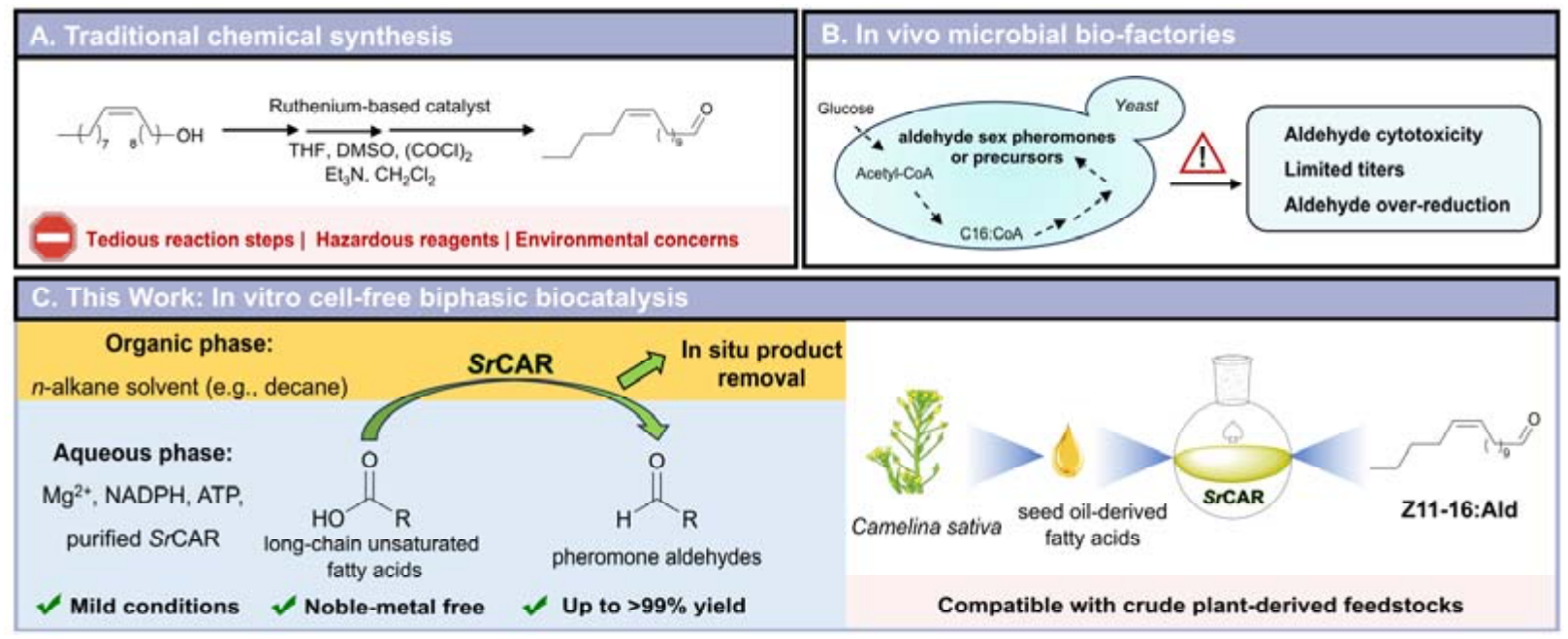
Synthesis of aldehyde-based insect sex pheromones. (A) Conventional chemical synthesis methods. (B) Synthesis in engineered yeast or plants as bio-factories. (C) This work: biocatalytic reduction of sex pheromone carboxylic acid precursors using *Sr*CAR.

## Results and Discussion

### Identification of a carboxylic acid reductase for long-chain pheromone fatty acids

To establish a downstream biocatalytic module for aldehyde pheromone production, an enzyme capable of directly reducing free fatty acids to aldehydes was required. Among the known enzyme classes catalyzing this transformation,^[27]^ carboxylic acid reductases (CARs) were selected for their properties. CARs accept free carboxylic acids, whereas fatty acyl-CoA reductases (FARs) require coenzyme A (CoA)-activated substrates, aldehyde oxidoreductases (AORs) catalyze a reversible reaction that thermodynamically favors aldehyde oxidation, and α-aminoadipate reductases (AARs) display negligible activity toward aliphatic fatty acid substrates.^[28]^ In total, a panel of 13 CARs previously reported to accept substrates structurally analogous to Z9-14:COOH and Z11-16:COOH was selected for evaluation. All CARs were over-expressed in *E. coli* BL21(DE3), and their activities toward Z9-14:COOH and Z11-16:COOH were assessed at 30 °C and pH 7.5 using cell-free crude extracts.

Unless otherwise stated, yields reported for analytical-scale reactions are analytical yields determined by GC–FID or GC–MS and expressed as the molar amount of product formed relative to the initial amount of substrate. Isolated yields refer only to products recovered after isolation and purification. As shown in Figure 2, *Tv*CAR from *Trametes versicolor* and *Mp*CAR from *Mycobacterium phlei* showed negligible activity toward both substrates, suggesting that these enzymes are poorly compatible with the long-chain unsaturated fatty acid substrates used in this study. In contrast, the majority of tested CARs exhibited significant and comparable catalytic activity toward both test substrates, with total product analytical yields (aldehyde + alcohol) of approximately 9–14% for Z9-14:COOH and 8–13% for Z11-16:COOH, respectively. It should be noted that the total product analytical yield, rather than aldehyde analytic yield alone, was used to assess the overall catalytic activity of each CAR, because the aldehyde product can undergo further reduction to the corresponding alcohol through endogenous *E. coli* reductases and, potentially, intrinsic aldehyde reductase activity of the CARs themselves.^[29]^

**Figure 2.**
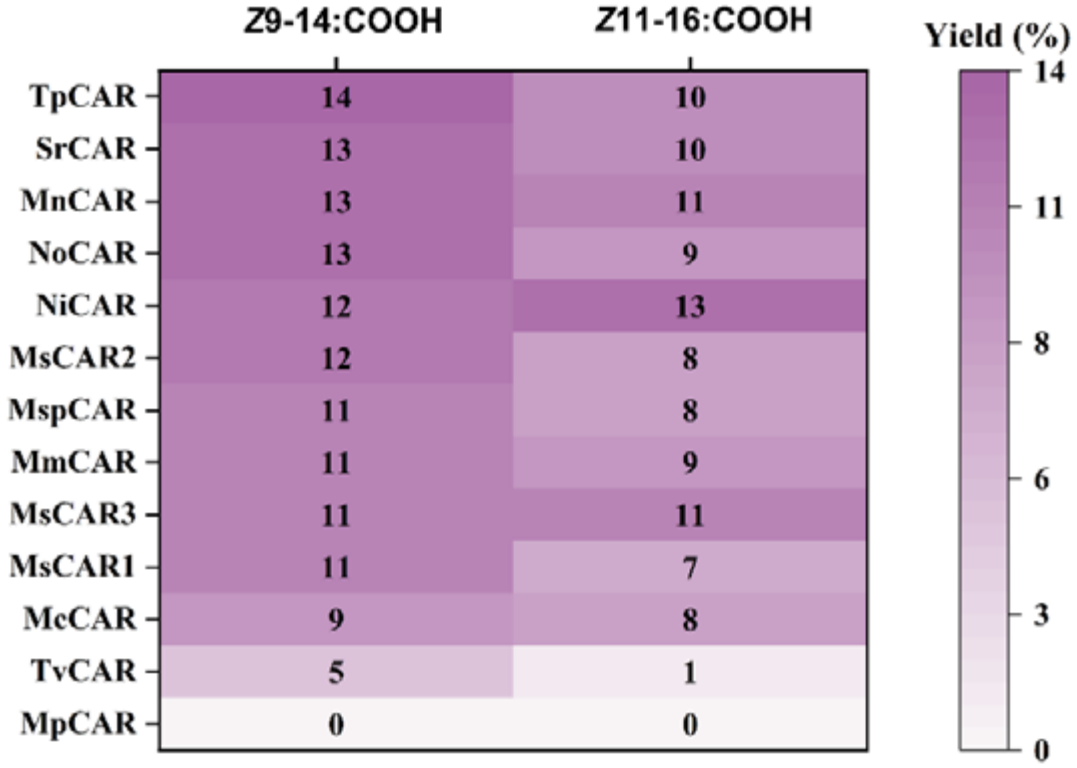
Enzyme screening for the reduction of Z9-14:COOH and Z11-16:COOH. Reaction (0.5 mL) contained the substrate (5 mM), DMSO (0.5%, v/v), 450 μL crude lysate (8 mL induced *E. coli*, pellet resuspended in 2 mL buffer, sonicated, clarified supernatant, 6.12 mg wet-cell-pellet equivalent), NADPH (5 mM), ATP (5 mM), MgCl_2_ (10 mM) and in sodium phosphate buffer (50 mM, pH 7.5). Reactions were incubated at 30 °C with shaking at 1000 rpm for 2 h. Analytical yield were calculated as: [(aldehyde + alcohol formed) / initial substrate] × 100%. Values were determined directly from the reaction mixture by GC–MS.

Although several CARs exhibited comparable activity toward the two focal substrates, additional criteria were considered to identify the most suitable biocatalyst for further platform development. The soluble expression of the active CARs was first assessed by SDS-PAGE (Figure S2). However, soluble expression does not necessarily reflect the amount of active enzyme, because CARs are produced as apo-enzymes and need phosphopantetheinylation by a PPTase, with CoA as the phosphopantetheine donor, to become active holo-enzymes.^[30]^ For *Mm*CAR, higher soluble expression levels were reported not to correspond to a higher specific activity, which was attributed at least in part to incomplete phosphopantetheinylation, possibly linked to limited CoA supply.^[30]^ In this study, all CARs were co-expressed with the Sfp PPTase from *Bacillus subtilis*, and no CoA precursor was added during cultivation. As the proportion of holo-CAR was not determined, expression levels were not used to rank the enzymes, and the activities in crude lysates should be taken as a comparison under the conditions tested. *Sr*CAR from *Segniliparus rotundus* DSM 44985 gave a total product analytical yield comparable to that of the best-performing CARs (Figure 2). In addition, previous biochemical characterization, the availability of structural information from closely related *Segniliparus* CARs, and successful protein engineering studies^[22, 31, 32]^ made *Sr*CAR an attractive scaffold. Considering its catalytic performance together with its engineering potential, *Sr*CAR was therefore selected as the biocatalyst for subsequent investigations.

### Optimization a biphasic cell-free biocatalytic platform for aldehyde pheromone production

The initial screening identified *Sr*CAR as a promising biocatalyst for the reduction of free fatty acids. However, the total product yield in the single-phase aqueous system remained relatively low, indicating that the reaction conditions could benefit from further optimization. Several factors may constrain CAR-catalyzed conversion under these conditions, including the poor aqueous solubility of long-chain fatty acid substrates, which could limit their accessibility to the enzyme, and the accumulation of reaction co-products such as NADP^+^, AMP and PPi, which have been reported to inhibit CAR activity.^[33]^ In addition, the accumulation of hydrophobic aldehyde products in the aqueous reaction phase could adversely affect reaction performance and favor their further reduction to the corresponding alcohols by endogenous *E. coli* reductases or *Sr*CAR itself. Although alcohol formation during CAR-catalyzed reactions has traditionally been attributed to endogenous *E. coli* reductases, recent evidence indicates that CAR R-domains can themselves catalyze the further reduction of released aldehydes to alcohols, with the extent of this side activity depending strongly on both the enzyme and the substrate.^[29]^ Rapid partitioning of the aldehyde product into an organic phase could therefore limit its availability for both host-derived and CAR-mediated over-reduction. In situ product removal (ISPR) with an alkane overlay is a viable strategy for CAR reactions, in which *n*-heptane has been used to trap aldehyde products.^[30, 34]^ We adopted a comparable biphasic configuration to address substrate availability and product extraction for the long-chain unsaturated pheromone precursors examined here. Consistent with these earlier findings,^[30]^ introducing *n*-heptane increased the total product yield from approximately 13% to 47% (Figure 3A), confirming that phase partitioning likewise benefits our cell-free system.

**Figure 3.**
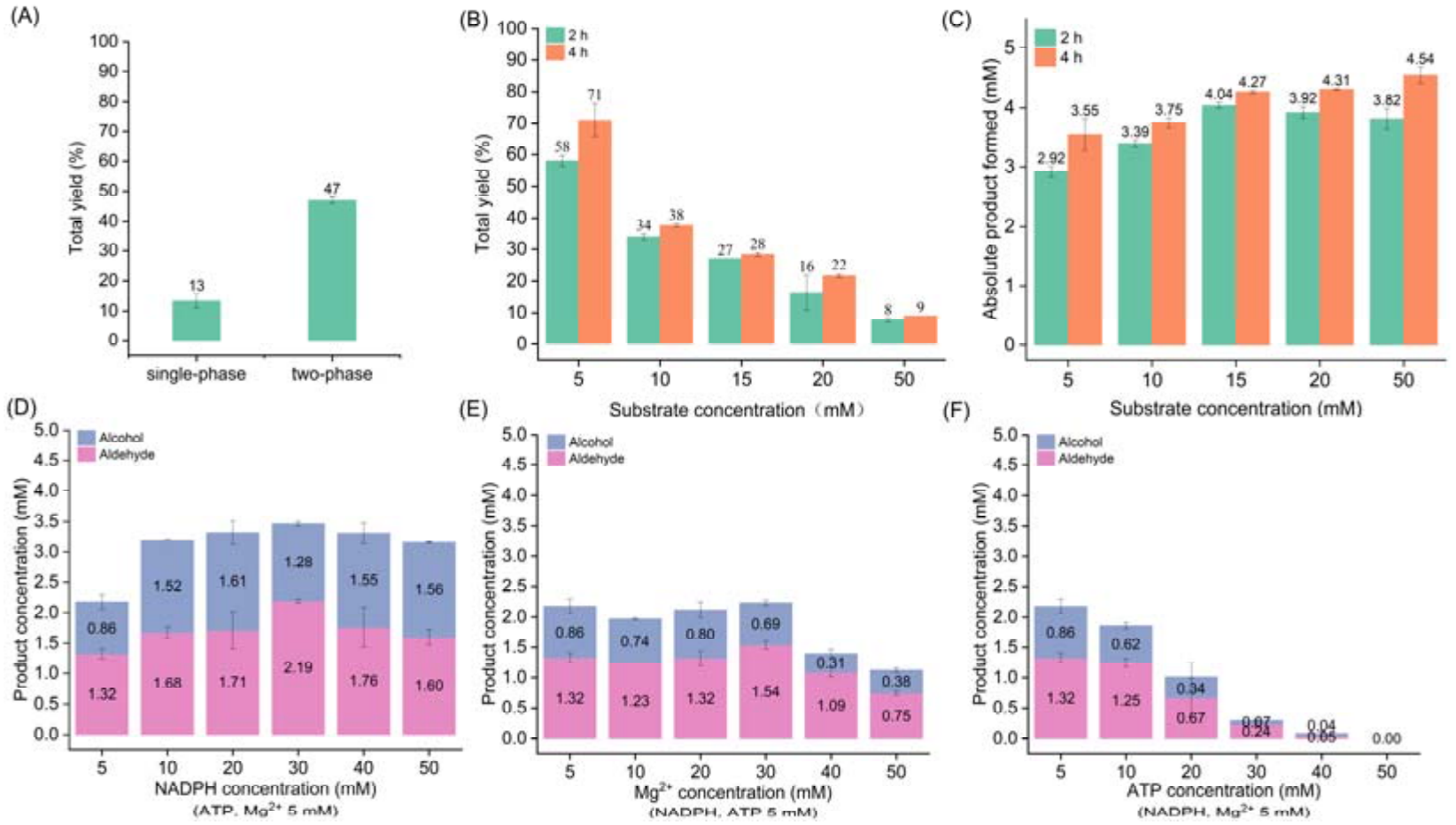
Optimization of the *Sr*CAR-based biphasic reduction platform for conversion of Z9-14:COOH. (A) Comparison of total product yield (aldehyde + alcohol) between monophasic and biphasic (*n*-heptane) reaction systems. (B) Effect of substrate concentration (5–50 mM) on total product yield (aldehyde + alcohol) at 2 h and 4 h reaction times under cofactor-excess conditions. (C) Absolute product formed (aldehyde + alcohol) in relation to substrate concentration at 2 h and 4 h reaction times under cofactor-excess conditions. (D) Effect of NADPH concentration on product distribution with fixed ATP (5 mM) and Mg^2+^ (5 mM). (E) Effect of Mg^2+^ concentration on product distribution with fixed NADPH (5 mM) and ATP (5 mM). (F) Effect of ATP concentration on product distribution (aldehyde and alcohol) with fixed NADPH (5 mM) and Mg^2+^ (5 mM). Error-bars indicate standard error of mean (n= 3 replicates).

Next, we sought to improve the efficiency of catalysis by optimizing additional reaction parameters, beginning with substrate concentration. Increasing substrate concentration progressively decreased the overall conversion yield (Figure 3B). When product formation was expressed as absolute concentration rather than fractional yield, the reaction appeared to reach a plateau at 4.0-4.5 mM total product despite further increases in substrate loading (Figure 3C). This observation indicates that increasing substrate concentration alone could not further enhance product formation, suggesting that other factors had become limiting under our experimental conditions. At a nominal substrate concentration of 5mM,) total yields of 58% and 71% were achieved at 2 h and 4 h, respectively. We therefore explored whether further optimization of cofactor supply could improve catalytic performance. The concentrations of the three required cofactors, NADPH, ATP, and Mg^2+^, were optimized systematically. Increasing NADPH concentrations substantially enhanced product formation, with maximal aldehyde production at 30 mM NADPH (Figure 3D). Mg^2+^ had only a small effect between 5 and 30 mM, again with the highest aldehyde concentration at 30 mM (Figure 3E), whereas increasing ATP concentration progressively reduced product formation (Figure 3F). Because CAR adenylation is ATP- and Mg^2+^-dependent, with Mg^2+^ neutralizing the charge of ATP and stabilizing the transition state,^[35]^ raising ATP at a fixed 5 mM Mg^2+^ cannot further increase the amount of MgATP^2−^ available once ATP exceeds the available Mg^2+^; the excess uncomplexed ATP can instead interfere with ATP-dependent enzymes under Mg^2+^-limited conditions,^[36]^ which may contribute to the progressive decline in product formation. Conversely, at a fixed ATP concentration of 5 mM, increasing Mg^2+^ from 5 to 30 mM does not markedly increase the amount of MgATP^2−^ formed, consistent with the negligible effect of Mg^2+^ on total product formation (Figure 3E). The importance of the Mg^2+^ balance for CAR has been demonstrated in cell-free cascades with ATP regeneration, where the polyphosphate used to regenerate ATP sequestered Mg^2+^ and suppressed CAR activity unless the Mg^2+^: polyphosphate ratio was maintained;^[37]^ in assays with purified CAR, reaction stalling owing to the interaction between the released PPi and Mg^2+^ was relieved by adding inorganic pyrophosphatase.^[35]^ Our system contains neither polyphosphate nor an ATP-regeneration cycle, and Mg^2+^ and ATP were not varied jointly; the concentrations of 30 mM NADPH, 5 mM ATP and 30 mM Mg^2+^ were therefore selected empirically for subsequent experiments.

With cofactor concentrations established, we next optimized the organic phase of the biphasic reaction system. Building on previous investigations of organic solvent selection and phase composition in CAR-catalyzed reactions, ^[30]^ we evaluated these parameters for the long-chain unsaturated pheromone precursors examined here. Because *n*-heptane may not necessarily provide optimal partitioning of the target products, six *n*-alkane solvents ranging from *n*-hexane to *n*-pentadecane were evaluated for both their compatibility with *Sr*CAR and their ability to extract the aldehyde product. All solvents were well tolerated, maintaining *Sr*CAR relative activity between 100% and 115% (Figure 4A). Although solvent identity had only a modest effect on enzyme activity, differences in product formation were observed among the solvents tested. The highest mean aldehyde concentration (2.14 mM) and overall product concentration (2.7 mM) were obtained with *n*-decane, while formation of the corresponding alcohol remained limited (0.56 mM) (Figure 4B). Based on this overall performance, *n*-decane was selected as the organic phase for all subsequent optimizations.

**Figure 4.**
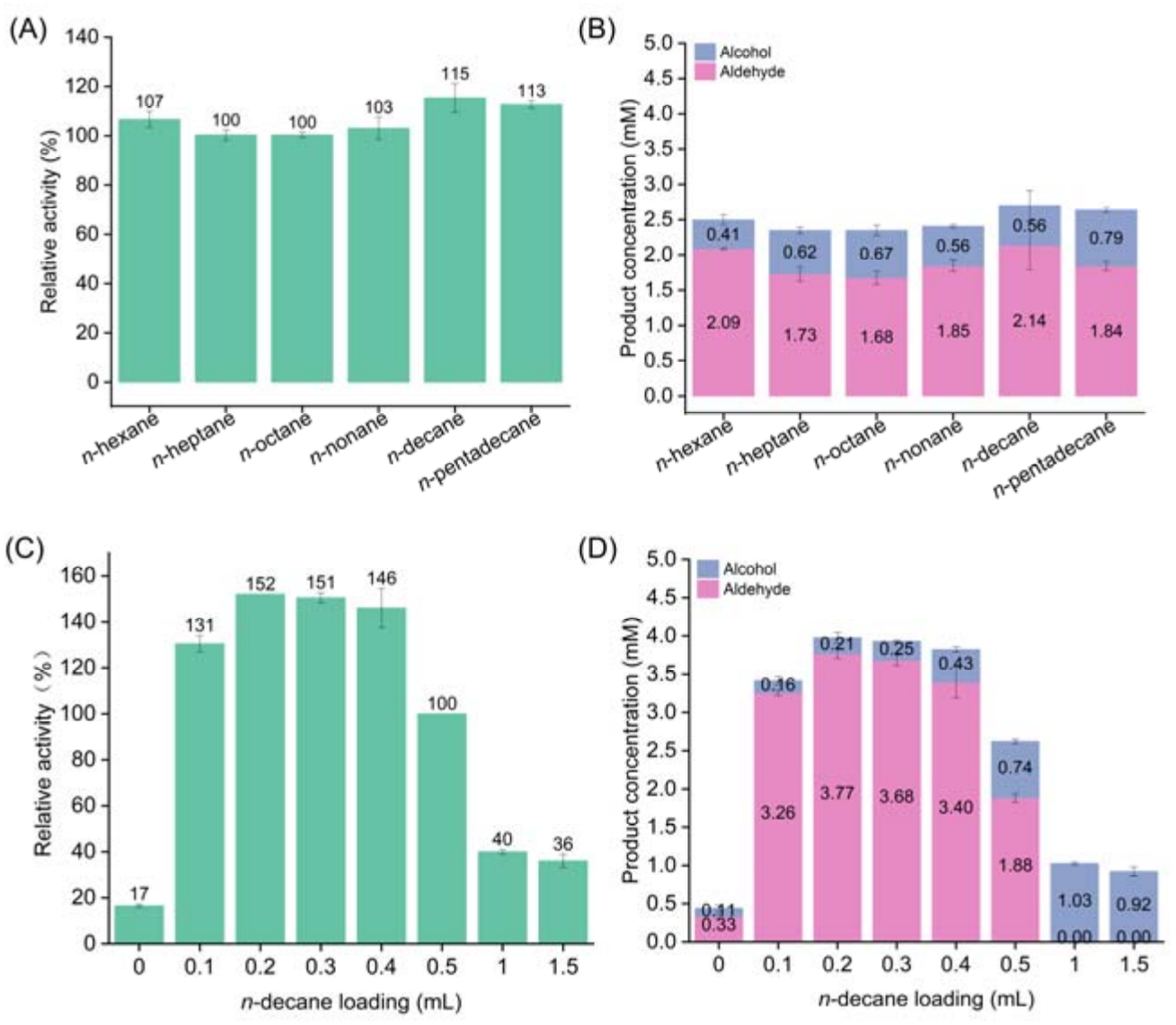
Optimization of the organic phase for the *Sr*CAR-based biphasic biocatalytic platform for conversion of Z9-14:COOH. (A) Effect of different *n*-alkane solvents (*n*-hexane, *n*-heptane, *n*-octane, *n*-nonane, *n*-decane, and *n*-pentadecane) on the relative activity of *Sr*CAR. The loading volume of each solvent was 0.5 mL. Relative activities are normalized to the heptane group (set as 100%). (B) Effect of the organic solvent on aldehyde and alcohol concentrations. (C) Effect of *n*-decane loading (0-1.5 mL) on the relative activity of *Sr*CAR in a 0.5 mL aqueous reaction system. The relative activity of the experimental group with 0.5 mL *n*-decane was defined as 100%. (D) Effect of *n*-decane loading on aldehyde and alcohol concentrations. Error-bars indicate standard error of mean (n= 3 replicates).

We next investigated the effect of *n*-decane loading on reaction performance. Increasing the *n*-decane volume markedly enhanced both *Sr*CAR activity and aldehyde production, reaching a maximum at *n*-decane loadings of 0.2-0.4 mL per 0.5 mL aqueous reaction mixture (152% relative activity and 3.77 mM aldehyde with 0.2 mL *n*-decane), while limiting alcohol formation to only 0.21 mM (Figure 4C, D). Further increases in *n*-decane loading progressively reduced both enzyme activity and aldehyde production, suggesting that excessive organic phase becomes detrimental to catalytic performance, possibly reflecting increased enzyme exposure to the aqueous-organic interface. Consequently, 0.2 mL per 0.5 mL aqueous reaction was selected for subsequent experiments as the lowest *n*-decane loading providing maximal activity. These results highlight the importance of balancing efficient product extraction with preservation of enzyme activity when engineering biphasic CAR-catalyzed reactions.

Collectively, these optimizations increased the total product yield from approximately 10% in the initial monophasic reaction to approximately 80% (5 mM substrate), demonstrating that efficient reduction of long-chain fatty acid substrates requires coordinated optimization of substrate mass transfer, cofactor supply, and product extraction partitioning. To determine whether the optimized reaction conditions were specific to *Sr*CAR or generally transferrable to CAR-catalyzed fatty acid reduction, the optimized conditions were applied to the remaining CAR panel using Z9-14:COOH (5 mM) as the model substrate. With the exception of *Mp*CAR and *Tv*CAR, the enzymes produced similar aldehyde concentrations (approximately 3.0-3.8 mM) and total product yields of 65-78% (Figure S3), indicating that the improvement in reaction performance was not specific to *Sr*CAR but broadly transferable across a panel of CARs. These results indicate that the optimized biphasic reaction with optimized cofactor supply and ISPR strategy effectively alleviates process-level limitations and could be broadly compatible with diverse CARs active toward long-chain fatty acid substrates.

### Bioconversion of biologically relevant pheromone precursors with *Sr*CAR

Having established the optimized biphasic biocatalytic platform, we next evaluated its substrate scope using purified *Sr*CAR to assess its applicability toward a panel of biologically relevant monounsaturated insect pheromone fatty acid precursors, together with representative saturated fatty acids (Figure 5). Although CARs have been widely studied for aromatic and medium-chain aliphatic acid reduction,^[29, 30, 38-40]^ their application to long-chain unsaturated aliphatic fatty acids, which are key precursors of lepidopteran sex pheromones, remains underexplored, and the reported yields are often low. For selected substrates, the yields obtained with *Sr*CAR are comparable to those reported for chemical methods such as B(C_6_F_5_)_3_-catalyzed hydrosilylation^[41]^ and triflylpyridinium/HBpin-mediated reduction^[42]^. The present biphasic biocatalytic system provides a mild, complementary route to these pheromone aldehydes under aqueous-organic conditions. In our assays, *Sr*CAR exhibited excellent activity toward C14 unsaturated fatty acids. The two pheromone precursors Z9-14:COOH and Z7-14:COOH were converted in >99% and 92% yield, respectively. Two *E*-configured C14 substrates were also efficiently accepted, with E9-14:COOH and E11-14:COOH affording yields of 87% and 71%, respectively, indicating that *Sr*CAR readily accommodates both *Z*- and *E*-configured double bonds.

**Figure 5.**
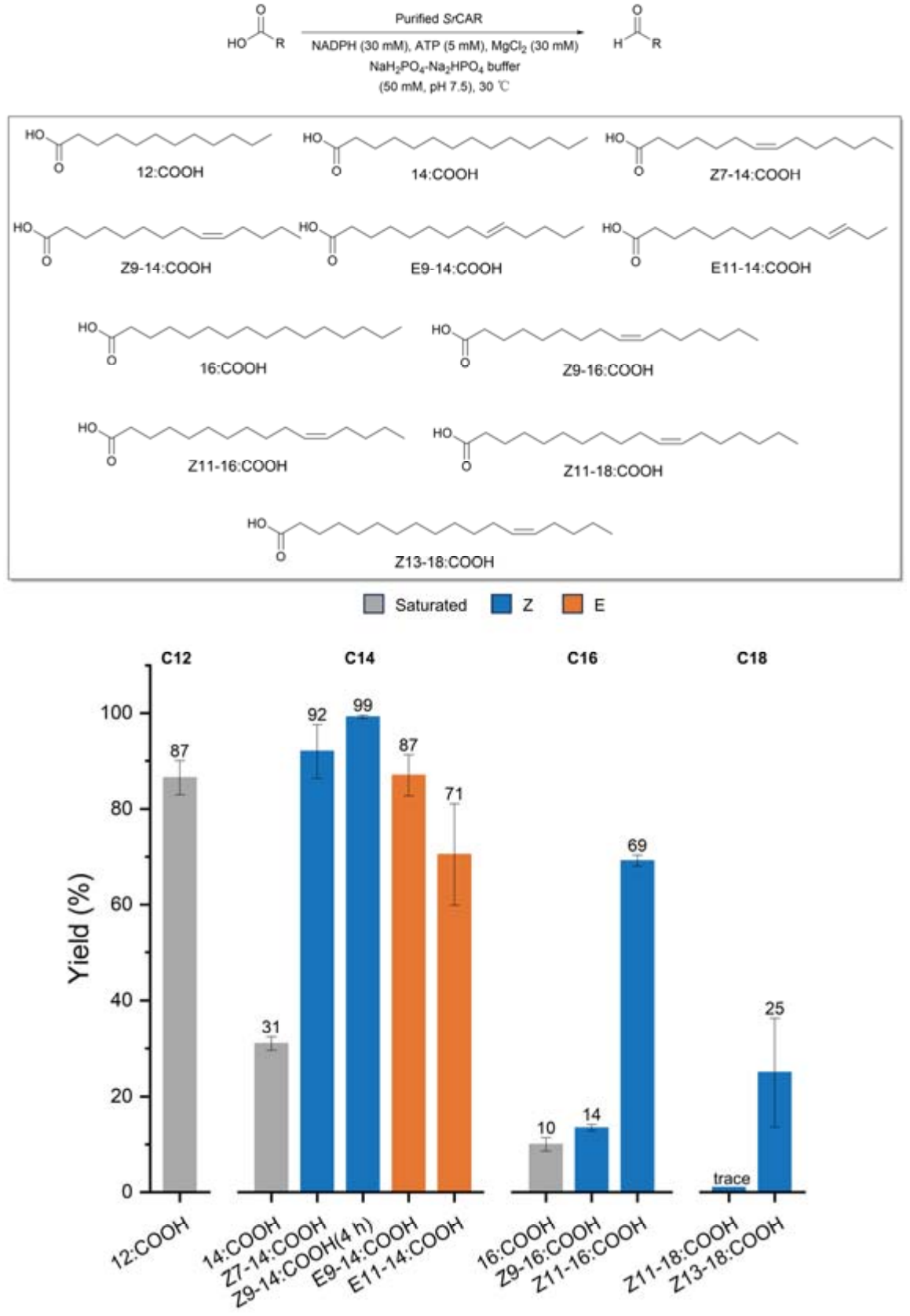
Biocatalytic reduction of biologically relevant pheromone fatty acid precursors. Reaction conditions (0.5 mL aqueous+0.2 mL *n*-decane): Substrate (3 mM), purified *Sr*CAR (0.072 mg/mL), NADPH (30 mM), ATP (5 mM), MgCl_2_ (30 mM) and DMSO (0.5%, v/v) in sodium phosphate buffer (50 mM, pH 7.5). The reaction was stirred at 30 °C, 1000 rpm, 24 h. Yield was determined by GC-FID. Yield = (the generated product/the initial substrate) × 100%. All experiments were performed in triplicate.

Catalytic performance became more substrate-dependent for longer-chain fatty acids. Among the C16 substrates, *Z*11-16:COOH, a major lepidopteran sex pheromone precursor included in our initial screening panel, afforded a yield of 69% after 24 h. In contrast, *Z*9-16:COOH reached only 14% yield, demonstrating that relatively subtle differences in substrate structure can markedly influence catalytic performance. Extension to C18 unsaturated fatty acids resulted in a further decrease in activity: Z13-18:COOH was converted in 25% yield, whereas *Z*11-18:COOH showed only trace conversion, suggesting that C18 unsaturated substrates are poorly accepted by *Sr*CAR under the present reaction conditions. Despite their identical chain lengths and similar physicochemical properties, these substrates exhibit markedly different yields, suggesting the double-bond position may also influence catalytic performance. These substrate-dependent differences may reflect, at least in part, constraints imposed by the geometry of the CAR substrate-binding pocket.^[32, 43]^

The influence of carbon chain length was further observed with saturated fatty acids. Conversion decreased progressively from 87% in the case of dodecanoic acid (12:COOH) to 31% for tetradecanoic acid (14:COOH), and only 10% for palmitic acid (16:COOH), indicating that increasing chain length strongly reduces catalytic efficiency. From an applied perspective, the poor conversion of palmitic acid is particularly noteworthy. As one of the dominant fatty acids in *Camelina sativa* seed oil, its limited reduction suggests that *Sr*CAR is unlikely to substantially convert this abundant saturated fatty acid when coupled with plant-derived precursor mixtures, thereby minimizing the formation of undesired aldehyde by-products. The progressive decline in activity with increasing chain length could, in principle, arise from either reduced substrate solubility or impaired enzyme–substrate compatibility. However, the observation that Z11-18:COOH and Z13-18:COOH exhibit markedly different conversions (trace vs. 25%) despite their identical chain lengths and similar physicochemical properties suggests that the positional effect of the double bond, rather than substrate solubility, serves as the primary determinant governing catalytic performance for C18 substrates. Taken together, these results indicate that active-site steric constraints constitute a major factor limiting *Sr*CAR activity toward longer-chain substrates, consistent with the substrate-binding pocket geometry reported for related *Segniliparus* CARs.^[32, 43]^

Collectively, these results define an operational substrate window encompassing C14-C16 unsaturated pheromone fatty acid precursors, for which the optimized biocatalytic platform affords moderate to excellent conversions. Although catalytic performance is strongly dependent on substrate structure, the efficient reduction of key lepidopteran sex pheromone precursors, including Z9-14:COOH and Z11-16:COOH, together with the limited activity toward abundant saturated fatty acids in plants, highlights the potential compatibility of the developed platform with plant-derived feedstocks. These substrate preferences provide a basis for the integration of the present cell-free biocatalytic platform with upstream metabolic engineering approaches for the sustainable production of aldehyde-type insect sex pheromones.

### Time-course analysis and preparative-scale validation

To characterize the reaction kinetics of the optimized biocatalytic platform, time-course experiments were performed using the representative pheromone precursors Z9-14:COOH and Z11-16:COOH at 3 mM substrate concentration. As shown in Figure 6, Z9-14:COOH was rapidly converted, reaching >90% yield within 2 h and >99% after 4 h. In contrast, Z11-16:COOH exhibited substantially slower reaction kinetics, affording 69% yield after 24h and 75% after 48 h. This difference is consistent with the substrate preferences observed in the substrate scope analysis, where C16 substrates were generally converted less efficiently than their C14 counterparts.

**Figure 6.**
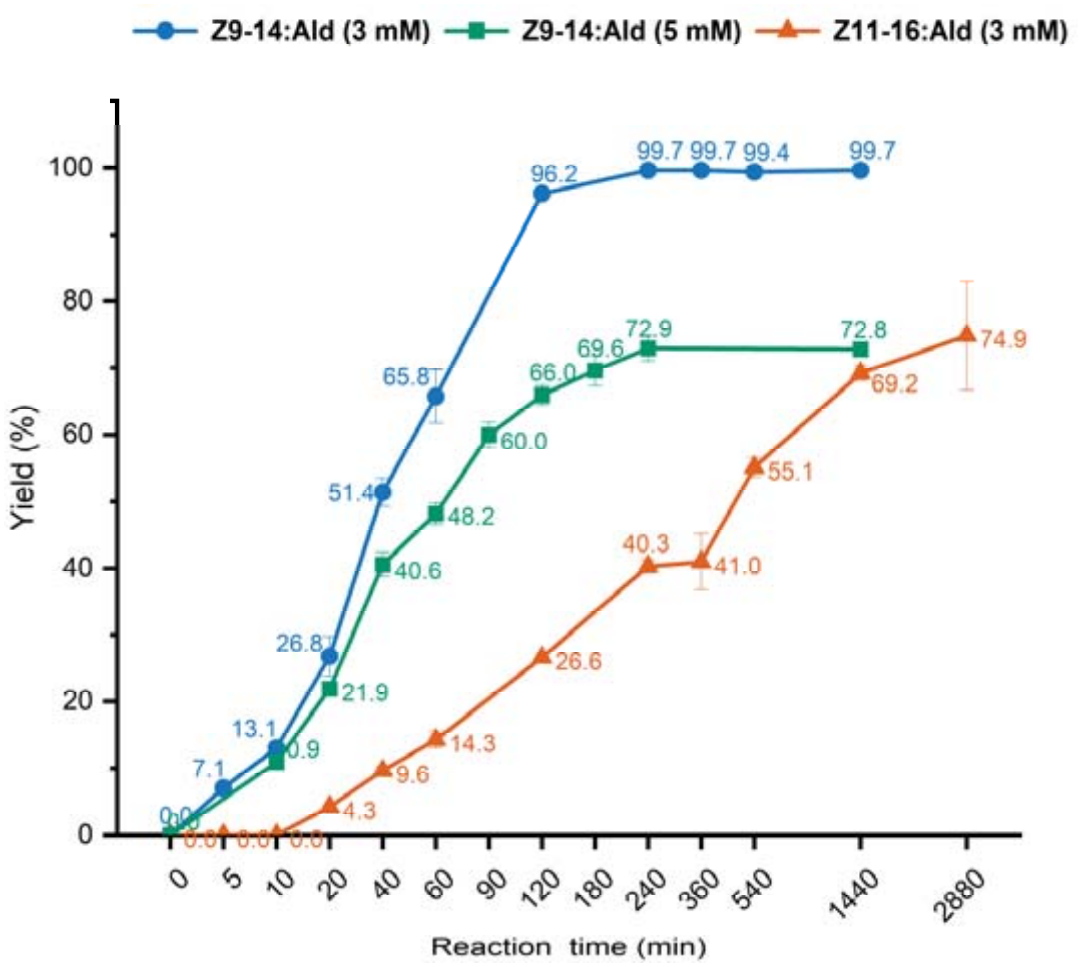
Reaction kinetics for the optimized *Sr*CAR platform. Time-course of Z9-14:Ald and Z11-16:Ald production from Z9-14:COOH (3 mM), Z11-16:COOH (3 mM), and Z9-14:COOH (5 mM) under optimized conditions. All experiments were performed in triplicate.

To evaluate the effect of increased substrate loading, the concentration of Z9-14:COOH was increased from 3 to 5 mM while simultaneously increasing the purified *Sr*CAR concentration from 0.072 to 0.2 mg/mL. Although the initial reaction rate remained comparable to the 3 mM reaction, yield plateaued at approximately 73% after 4 h and was not further improved by doubling the enzyme loading to 0.4 mg/mL (Table 1). These results indicate that increasing enzyme concentration alone is insufficient to overcome the reaction plateau observed at elevated substrate concentrations, suggesting that other process-level factors become rate-limiting under these conditions.

**Table 1.** Effect of substrate concentration and purified *Sr*CAR loading on Z9-14:Ald yield after 24 h.^[a]^.

| Substrate concentration ( mM) | 3 | 5 | 5 |
|---|---|---|---|
| *Sr*CAR loading (mg/mL) | 0.072 | 0.2 | 0.4 |
| Z9-14: Ald yield (%) | 99.1 | 72.9 | 72.8 |

[a] All experiments were performed in triplicate.

The practical applicability of the optimized platform was next evaluated in a preparative-scale reaction. Z9-14:Ald was synthesized in a 30 mL reaction under the optimized conditions, reaching complete substrate conversion within 24 h. Following simple extraction and purification, the target aldehyde was isolated in 74% yield with a titer of approximately 0.54 g/L. The platform was further applied to Z11-16:COOH under the same conditions, affording Z11-16:Ald in an isolated yield of 31% within 48 h, with a product titer of approximately 0.22 g/L, demonstrating that it is applicable to one of the most widespread aldehyde pheromone precursors used by lepidopteran species. The biphasic reaction system also enabled straightforward recovery of the aldehyde product from the organic phase, simplifying downstream processing. These results compare favorably with reported chemical synthesis routes to Z11-16:Ald, which either require toxic reagents such as oxalyl chloride and chlorinated solvents to achieve 71% yield in two steps,^[9]^ or afford only 48% total yield over six steps.^[12]^ The CAR-catalyzed reduction exclusively utilizes NADPH and ATP as stoichiometric cofactors, producing only AMP and NADP^+^ as co-products. In contrast, chemical synthetic routes require stoichiometric metal hydrides or toxic halogenating reagents and generate large amounts of inorganic waste. Compared with biosynthetic approaches that involve either multi-step fermentation processes^[14]^ or an additional chemical oxidation of the biosynthesized alcohol^[13]^, the present in vitro biphasic system enables direct aldehyde production with simple product recovery from the organic phase. However, a quantitative comparison of the material efficiency of the different approaches remains to be established.

Together, these results demonstrate that the optimized cell-free platform provides a functional downstream biocatalytic module for converting renewable pheromone fatty acid precursors into aldehyde-type lepidopteran sex pheromones, thereby supporting its integration with plant-based production platforms for sustainable aldehyde pheromone manufacture.

### Direct conversion of fatty acid mixtures from *Camelina*-derived feedstock

To evaluate the compatibility of the optimized biocatalytic platform with renewable feedstocks, the the *Sr*CAR-ISPR system was applied directly to a fatty acid mixture derived from transgenic *Camelina sativa* seed oil without prior enrichment. The crude fatty acid mixture (1.2 mg mixture per reaction) contained approximately 32% Z11-16:COOH (w/w) together with various endogenous C16 and C18 saturated and unsaturated fatty acids (Figure 7A, pie chart). The amount of feedstock supplied to the reaction was adjusted to provide an initial Z11-16:COOH concentration of 3 mM. After 48 h, Z11-16:Ald was detected in the organic phase, demonstrating that *Sr*CAR can directly convert the target pheromone precursor within a complex plant-derived fatty acid mixture (Figure 7B). As estimated from GC-MS peak areas, Z11-16:Ald accounted for approximately 53% of the total aldehyde product detected in the organic phase, with the remainder comprising aldehydes derived from C18 unsaturated fatty acids (Figure 7B, pie chart). Aldehydes derived from endogenous fatty acids, including Z9,Z12-18:Ald and Z9,Z12,Z15-18:Ald, were also detected, indicating that these components of the feedstock can act as competing CAR substrates. The mass-based yield of Z11-16:Ald (mg aldehyde per mg seed oil-derived fatty acid mixture) was approximately 2.4%.

**Figure 7.**
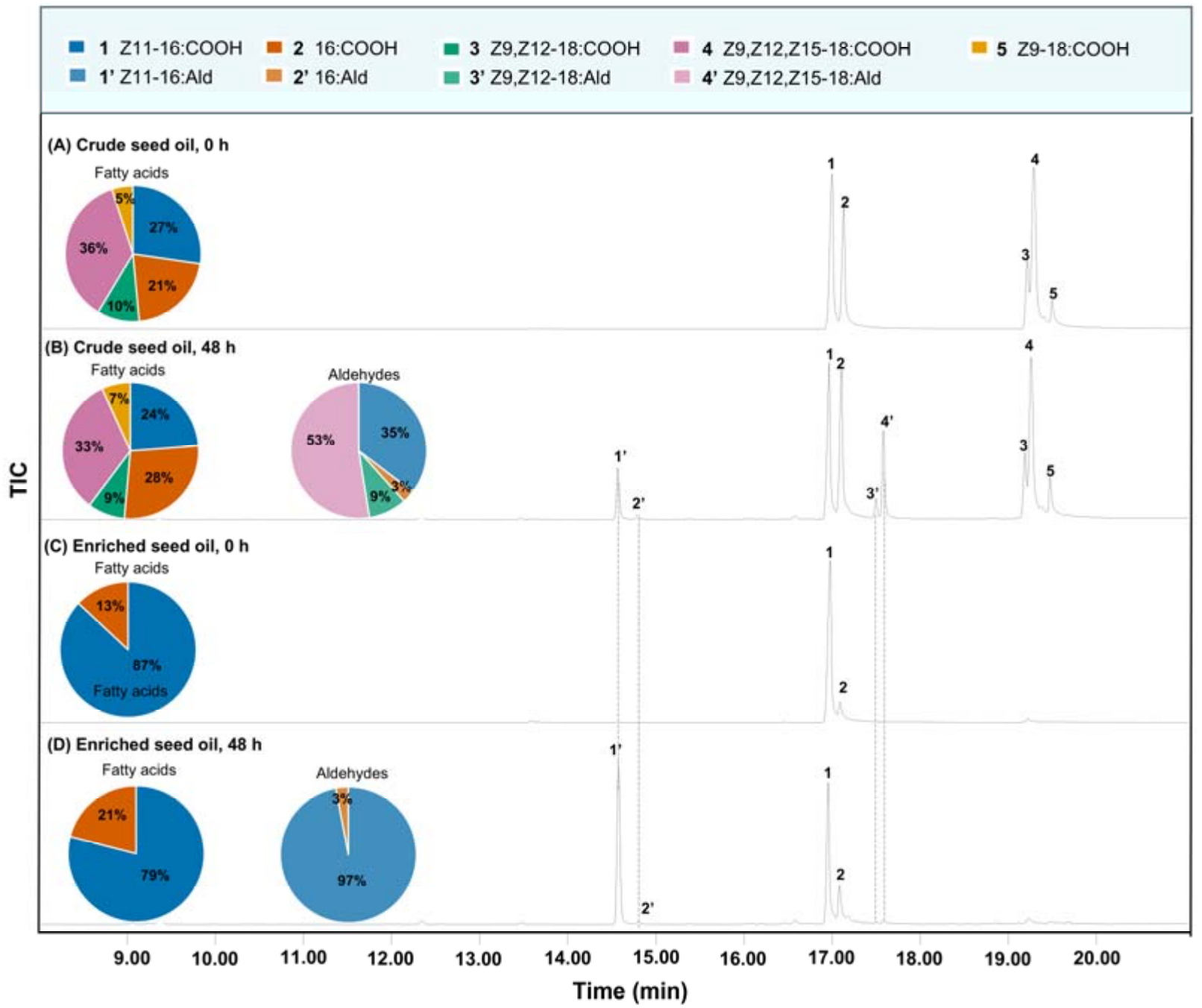
Direct *Sr*CAR-catalyzed conversion of *Camelina*-derived fatty acid feedstocks. Representative GC-MS total ion chromatograms are shown before (0h) and after (48 h) bioconversion for (A, B) the crude fatty acid mixture containing ∼32% Z11-16:COOH and (C, D) the Z11-16:COOH-enriched fatty acid mixture containing ∼79% Z11-16:COOH. Feedstock amounts of 1.2 and 0.5 mg per reaction, respectively, were used to provide an initial Z11-16:COOH concentration of 3 mM in both cases. Pie charts show the relative composition of fatty acids and aldehydes. Relative distributions were estimated from GC-MS total ion chromatogram (TIC) peak areas and are intended to illustrate compositional trends rather than absolute concentrations. Reaction conditions: purified *Sr*CAR (0.15 mg/mL), NADPH (30 mM), ATP (5 mM), MgCl_2_ (30 mM), decane (0.2 mL), NaPi buffer (50 mM, pH 7.5), 1000 rpm, 30 °C, 48 h. Chromatograms are representative of three independent reactions.

To determine whether enrichment of the target precursor could improve conversion, and product selectivity in particular, the *Camelina*-derived fatty acid mixture was subjected to fractionation to increase the relative Z11-16:COOH content from 32% to approximately 79% (w/w) (Figure 7C). The enriched preparation was again supplied at an initial Z11-16:COOH concentration of 3 mM (0.5 mg mixture per reaction). Following 48 h of reaction, Z11-16:Ald production increased to approximately 0.132 mg per reaction, while aldehydes derived from endogenous fatty acids were markedly reduced (Figure 7D). Z11-16:Ald represented approximately 97% of the total detected aldehyde product, compared with 53% in the crude feedstock reaction (Figure 7D, pie chart), confirming that precursor enrichment substantially improved product selectivity. Thus, enrichment of the target precursor substantially shifted the product formation toward Z11-16:Ald, giving a mass-based yield of approximately 26%—a ten-fold improvement compared with the crude feedstock (Figure 7D).

These results demonstrate that the *Sr*CAR-ISPR system can directly process complex plant-derived fatty acid mixtures without extensive purification. Importantly, the formation of aldehydes from endogenous fatty acids further indicates that the lower selective conversion to Z11-16:Ald observed with the crude feedstock does not necessarily reflect reduced CAR activity, but may instead result, at least in part, from competition among multiple fatty acid substrates for *Sr*CAR. Enrichment of Z11-16:COOH reduces the abundance of competing substrates and consequently increases selectivity toward the desired pheromone aldehyde. These findings therefore highlight a trade-off between minimal upstream feedstock processing and downstream product selectivity, which will be an important consideration when integrating plant-based precursor production with cell-free pheromone biosynthesis. Future engineering of the *Sr*CAR substrate-binding pocket to favor C16 over C18 fatty acids may provide an alternative strategy to upstream feedstock enrichment for improving product selectivity from complex plant-derived lipid mixtures.

## Conclusion

In this work, we developed a cell-free biocatalytic platform for the direct reduction of long-chain fatty acid precursors into aldehyde-type insect sex pheromone compounds. Systematic optimization of the reaction platform, including optimization of in situ product removal, cofactor supply, and reaction conditions, increased total product yields from 10 to 80%, enabling efficient conversion of a broad range of structurally diverse and biologically relevant long-chain fatty acid substrates. The platform efficiently converted synthetic Z9-14:COOH and Z11-16:COOH –two precursors of key pheromone compounds of many lepidopteran pest insects– into the corresponding aldehyde pheromones. Further evaluation demonstrated that the biocatalytic system remained effective when applied to crude or enriched fatty acid substrates derived from transgenic *Camelina sativa* seed oil. Importantly, these results establish a downstream biocatalytic step linking upstream metabolic engineering of pheromone fatty acid precursors with the biocatalytic production of aldehyde pheromones.

Compared with conventional chemical reduction methods, good to excellent reaction yields were obtained under mild reaction conditions without the need for high-cost metal catalysts or toxic reducing agents. This approach could thus provide a sustainable alternative for the efficient synthesis of aldehyde-type insect sex pheromones. However, we acknowledge that the use of renewable feedstocks and enzymatic catalysis alone do not automatically translate in a more sustainable process. The current system requires addition of NADPH and ATP in excess, which adversely affects reaction mass efficiency. Furthermore, the relatively low substrate loading and the associated solvent and reagent requirements are unfavorable in terms of process mass intensity and E-factor. Established enzymatic cofactor regeneration systems based on glucose dehydrogenase (GDH) for NADPH recycling and polyphosphate kinase (PPK) for ATP regeneration have already been successfully coupled to CAR-catalyzed reactions^[33, 44, 45]^ and thus represent a promising strategy for improving the economic feasibility of our approach. Implementation of such regeneration systems, together with increased substrate loading, would be important next steps toward improving the material efficiency of the process and enabling a meaningful comparison with conventional chemical synthesis routes. Together, this work provides a foundation for integrated biomanufacturing strategies combining engineered oilseed crops with cell-free biocatalysis for the sustainable production of aldehyde-type insect sex pheromones.

## Experimental Section

### Materials

Unless otherwise noted, all chemicals and reagents were obtained from commercial suppliers (Sigma-Aldrich, Aladdin, Macklin, Sangon Biotech) and used without further purification. Na_2_HPO_4_-NaH_2_PO_4_ buffer (abbreviated as NaPi buffer; 50 mM, pH 7.5) was used as the buffering system unless otherwise specified. *E. coli* BL21(DE3) was obtained from GENERALBIOL (China). *E. coli* cells were grown using Luria-Bertani medium (LB). pRSFDuet-1 was used as the cloning and expression vector for all enzymes described in this study.

### Construction of the carboxylic acid reductase library

The DNA sequences encoding *Mp*CAR, *Ms*CAR1, *Ms*CAR2, *Ms*CAR3, *Ni*CAR, *No*CAR, *Tp*CAR, *Sr*CAR, *Mm*CAR, *Mc*CAR, *Msp*CAR, *Tv*CAR, *Mn*CAR (Supporting Information, Table S1) were codon-optimized for expression in *Escherichia coli* and chemically synthesized (GENERALBIOL, China). Each CAR gene was individually cloned into the pRSFDuet-1 expression vector together with the gene *Sfp* which encodes a phosphopantetheinyl transferase (PPTase) from *Bacillus subtilis* to enable post-transcriptional activation of the CARs through phosphopantetheinylation. The resulting constructs were transformed into *E. coli* BL21 (DE3) for co-expression. Multiple sequence alignments were generated using CLUSTALW^[25]^ (https://www.genome.jp/tools-bin/clustalw) and visualized using ESPrit^[26]^ (http://espript.ibcp.fr).

### Optimized reaction conditions for crude lysate biotransformations

The biphasic reaction system consisted of 0.5 mL aqueous phase and 0.2 mL *n*-decane as the organic phase (0.7 mL total volume). The aqueous phase contained NaPi buffer (50 mM, pH 7.5), substrate (5 mM), 450 μL of crude lysate (prepared from 8 mL of induced *E. coli* culture with OD_600_ = 3.4; cells were harvested, resuspended in 2 mL buffer, sonicated, and centrifuged, and the resulting supernatant was used as the crude lysate; this aliquot corresponded to 6.12 mg wet cell pellet equivalent), DMSO (0.5%, v/v), NADPH (30 mM), ATP (5 mM) and MgCl_2_ (30 mM). Reactions were incubated at 30 °C with shaking at 1000 rpm for 2 h. Unless otherwise indicated, substrate concentrations refer to nominal concentrations calculated from the amount of substrate added relative to the aqueous reaction volume, rather than to experimentally determined dissolved substrate concentrations. Reaction products were quantified by GC-FID as described in the Supporting Information.

### Preparative-scale reduction of Z9-14:COOH and Z11-16:COOH

The preparative-scale reduction reaction was carried out in a 50 mL three-neck flask equipped with a magnetic stirrer. The reaction mixture (30 mL) contained Z9-14:COOH or Z11-16:COOH (3 mM), purified *Sr*CAR (0.072 mg/mL), DMSO (0.5%, v/v), NADPH (30 mM), ATP (5 mM), MgCl_2_ (30 mM) and NaPi buffer (50 mM, pH 7.5). *n*-decane (12 mL) was added as the organic phase, giving a final reaction volume of 42 mL. Reactions were stirred at 30 °C for 24 h for (*Z*)-9-tetradecenoic acid (Z9-14:COOH) and 48 h for (*Z*)-11-hexadecenoic acid (Z11-16:COOH). Following incubation, the phases were separated by centrifugation (2934 rcf, 10 min), and the organic phase was collected, dried over anhydrous Na_2_SO_4_, and concentrated under a gentle stream of nitrogen. Product formation was quantified by GC-FID as described in the Supporting Information.

### Preparation of crude and enriched fatty acid mixtures from *Camelina sativa* seed oil

Crude fatty acid mixture. Seeds were obtained from field-grown transgenic *Camelina sativa* lines previously engineered by our group [8]. Ground seeds were extracted with *n*-heptane overnight at room temperature according to the previously described seed-processing protocol.^[8]^ Following solvent removal, the extracted seed oil was subjected to base methanolysis using KOH in methanol to convert the constituent triacylglycerols into fatty acid methyl esters (FAMEs). The resulting FAME mixture was subsequently hydrolyzed with aqueous NaOH to generate the corresponding free fatty acids. The resulting crude fatty acid mixture contained approximately 32% (w/w) Z11-16:COOH and was used for CAR-catalyzed conversion without further purification.

Enriched fatty acid mixtures. For preparation of an enriched Z11-16:COOH substrate, the FAME mixture obtained from the transgenic *C. sativa* seed oil was fractionated by short-path distillation. A fraction containing 60% Z11-16 methyl ester was subsequently subjected to two rounds of urea complexation to remove most of the remaining saturated fatty acid methyl esters, yielding a fraction containing 79% Z11-16 methyl ester. This enriched FAME fraction was then hydrolyzed with aqueous NaOH to generate the corresponding free fatty acids prior to CAR-catalyzed conversion.

### CAR-catalyzed conversion of crude and Z11-16:COOH-enriched fatty acid mixtures derived from *Camelina sativa* seed oil

Biphasic reactions consisted of 0.5 mL aqueous phase and 0.2 mL *n*-decane as the organic phase (0.7 mL total volume). The aqueous phase contained NaPi buffer (50 mM, pH 7.5), *Sr*CAR (0.15 mg/mL), DMSO (0.5%, v/v), NADPH (30 mM), ATP (5 mM) and MgCl_2_ (30 mM). Either the crude fatty acid mixture (1.2 mg; ∼32% Z11-16:COOH) or the Z11-16:COOH enriched fatty acid mixture (0.5 mg; ∼79% Z11-16:COOH) was used as substrate, corresponding to 0.38 and 0.40 mg of Z11-16:COOH per reaction, respectively (∼3 mM). Reactions were incubated at 30 °C with shaking at 1,000 rpm for 48 h. After incubation, reaction products were analyzed by GC-MS as described in the Supporting Information.

## Supporting information

Support information

## Acknowledgements

This work was supported by the Key R&D Program of Zhejiang (grant no. 2024SSYS0102), the Hangzhou Natural Science Foundation Project (No. 2024SZRYBC40001), and the National Natural Science Foundation of China (grant no. 32402446).

## Entry for the Table of Contents

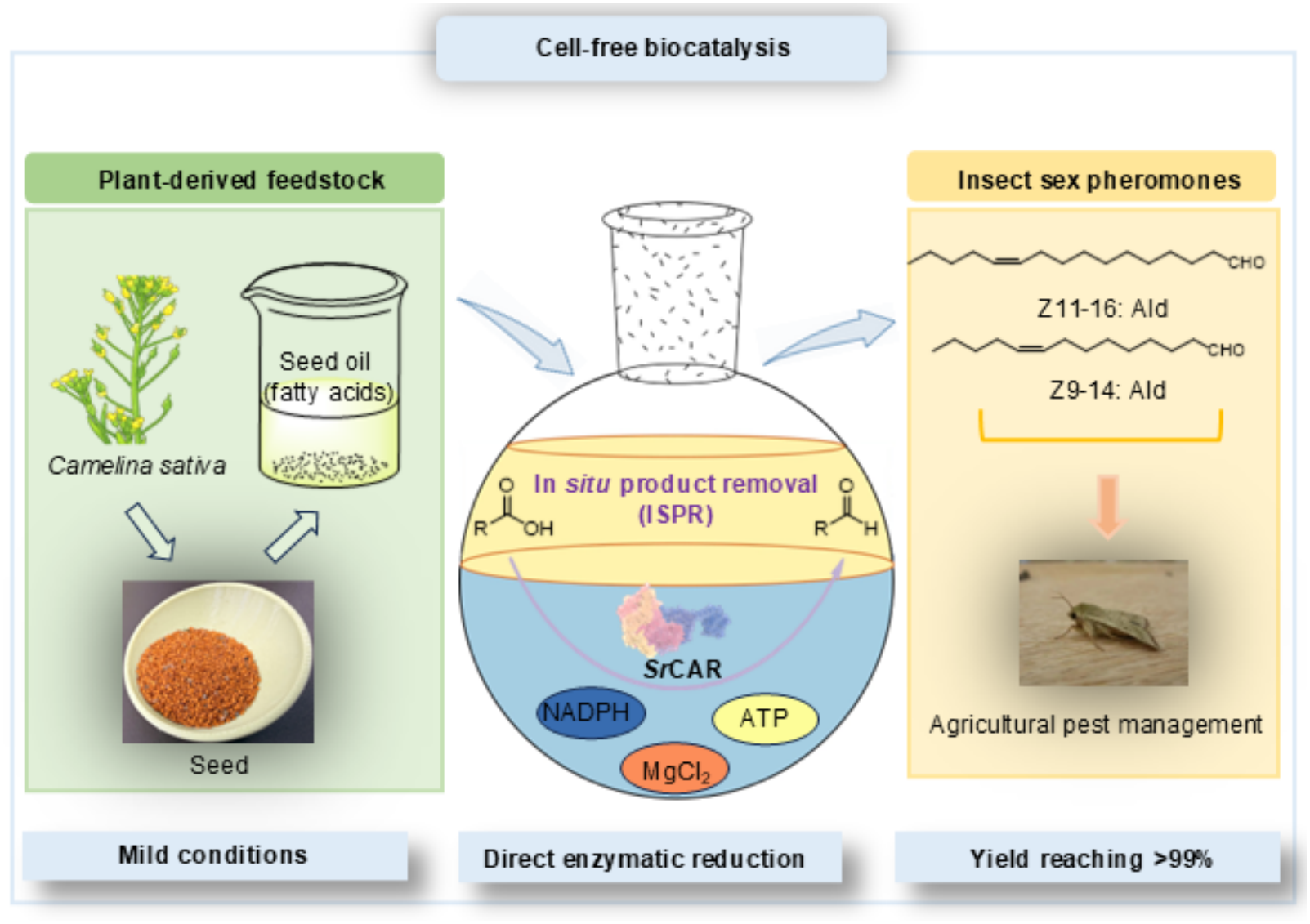

Cell-free biocatalysis bridges plant-based fatty acid production and pheromone aldehyde synthesis. Carboxylic acid reductase from *Segniliparus rotundus* (*Sr*CAR), with biphasic product removal, converts long-chain fatty acids into pheromone aldehydes, reaching >99% yields. Direct conversion of fatty acid mixtures from engineered *Camelina sativa* seed oil demonstrates compatibility with renewable lipid feedstocks.

