## Supplementary material for "A modular cell-free biocatalytic platform for aldehyde insect pheromone production": Support information

e-mail: [pheromics@outlook.com](mailto:pheromics@outlook.com);

[wanghonglei@xhlab.ac.cn](mailto:wanghonglei@xhlab.ac.cn);

christer.lofstedt@xhlab.ac.cn;

**List of Contents**

**Supplementary Experimental Methods**

1. Genome mining-based library construction
2. Expression conditions of candidate genes
3. Enzyme library screening
4. Analytical methods

**Supplementary Data**

**Table S1.** List of protein information of enzymes used in this study. (S4)

**Figure S1.** Multiple sequence alignments of the CARs used in this study. (S5-S7)

**Figure S2.** SDS-PAGE analysis of CAR expression and solubility. (S8)

**Figure S3.** Evaluation of the optimized reaction conditions across a panel of CARs. (S9)

**Figure S4.** Substrate scope of purified *Sr*CAR toward long-chain fatty acids under various reaction conditions. (S10)

**Supplementary experimental methods**

1. **Genome mining-based library construction**

The DNA sequences encoding *Mp*CAR, *Ms*CAR1, *Ms*CAR2, *Ms*CAR3, *Ni*CAR, *No*CAR, *Tp*CAR, *Sr*CAR, *Mm*CAR, *Mc*CAR, *Msp*CAR, *Tv*CAR, *Mn*CAR (Supporting Information, Table S1) were codon-optimized and chemically synthesized (GENERALBIOL, China). All genes were cloned into the pRSFDuet-1 (GENERALBIOL, China) together with the gene *Sfp* which encodes a phosphopantetheinyl transferase (PPTase) from *Bacillus subtilis.* Purified plasmids were subsequently transformed into *E. coli* BL21 (DE3) (GENERALBIOL, China) for heterologous expression. Multiple sequence alignments were performed using CLUSTALW (https://www.genome.jp/tools-bin/clustalw) and visualized using ESPrit (<http://espript.ibcp.fr>).

2. **Expression conditions of candidate genes.**

*E. coli* BL21 (DE3) cells harboring the respective expression constructs were cultured in 50 mL Luria-Bertani (LB) medium supplemented with antibiotics (50 μg/mL kanamycin) at 37 ℃ and 200 rpm until the OD_600_ reached 0.6-0.8. Protein expression was induced by addition of IPTG to a final concentration of 0.1 mM), followed by incubation at 18 ℃ for 15-16 hours. No CoA or CoA precursor was added during cultivation or induction.

Cells were harvested by centrifugation (2934 rcf, 10 min, 4 ℃), washed twice with sodium phosphate (NaPi) buffer (50 mM, pH 8.0), and resuspended in the same buffer. Cells were disrupted by sonication in an ice-water bath to prevent overheating, and the resulting homogenates were centrifuged (4,000 rpm, 30 min, 4 ℃) to remove cell debris. Unless otherwise stated, the resulting supernatants, hereafter referred to as crude lysates, were used for SDS-PAGE analysis and enzymatic assays.

3. **Enzyme library screening**

The reaction mixture (0.5 mL) contained NaPi buffer (50 mM, pH 7.5), substrate Z9-14:COOH or Z11-16:COOH (5 mM), 450 μL crude lysate (prepared from 8 mL of induced *E. coli* culture with OD₆₀₀ = 3.4; cells were harvested, resuspended in 2 mL buffer, sonicated, and centrifuged, and the resulting supernatant was used as the crude lysate; this aliquot corresponded to 6.12 mg wet cell pellet equivalent), DMSO (0.5%, v/v), NADPH (5 mM), ATP (5 mM) and MgCl_2_ (10 mM). Reactions were incubated at 30 °C with shaking at 1,000 rpm for 2 h and subsequently analyzed by GC-MS as described below.

4. **Analytical methods**

**GC-FID analysis.** GC‑FID analyses were performed using an Agilent 8890 GC system equipped with a FID detector, a G2614A autosampler tray, and a G2613A automatic liquid sampler. Separation was achieved on an HP‑5 GC column (30 m × 0.32 mm i.d., 0.25 μm film thickness; Agilent Technologies, USA) using nitrogen as the carrier gas at a flow rate of 2 mL/min under constant‑flow mode. Samples (1 μL) were injected in split mode with a split ratio of 5:1. The GC inlet temperature was set to 300 °C. The oven temperature was initially held at 140 °C, followed by an increase of 2 °C/min to 163.5 °C, and then ramped at 10 °C/min to 250 °C. The post‑run time was set to 3 min. The FID detector was maintained at 300 °C.

**GC-MS analysis.** The products obtained from the *Sr*CAR-catalyzed reduction of fatty acid mixtures derived from *Camelina sativa* seed oil were analyzed using an Agilent 8890 series gas chromatograph coupled to an Agilent 5977C mass detector (EI, 70 eV). Separation was achieved using an HP-5ms GC column (30 m × 0.25 mm i.d., 0.25 μm film thickness; Agilent Technologies, USA) and helium as the carrier gas under constant-flow mode at a flow rate of 1.0 mL/min. Samples (1 μL) were injected in split mode with a split ratio of 5:1. The GC inlet temperature was set to 300 °C. The transfer line temperature was maintained at 250 °C. The oven temperature was initially maintained at 140 °C, followed by an increase of 2 °C/min to 163.5 °C to achieve baseline separation of the target aldehyde from structurally similar fatty acid derivatives, then ramped at 10 °C/min to 250 °C. The post-run time was set to 7 min. Full scan spectra were recorded over an *m/z* mass range of 30-400. Data were analyzed using the ChemStation software (Agilent, Technologies, USA). Compounds were identified by comparison of their retention times and mass spectra with those of synthetic standards.

Quantification by GC-FID and GC-MS was achieved using an external calibration approach. Authentic aldehyde and alcohol standards were serially diluted to generate compound-specific calibration curves based on chromatographic peak areas. No internal standard was added to the samples.

**Supplementary Data**

**1. Cloning and expression**

1.1 Cloning and expression of candidate enzymes

**Table S1.** List of protein information of enzymes used in this study.

| **Enzyme** | **Source** | **GenBank Accession Number** | **Predicted molecular weight (kDa)** | **Protein sequence identity (%)**^a^ |
| --- | --- | --- | --- | --- |
| *Mp*CAR | *Mycobacterium phlei* | WP_003889896.1 | 127.0 | 68 |
| *Ms*CAR1 | *Mycolicibacterium*  *smegmatis* | AFP42026.1 | 129.9 | 54 |
| *Ms*CAR2 |  | WP_011728718.1 | 128.0 | 71 |
| *Ms*CAR3 |  | WP_011730755.1 | 127.6 | 55 |
| *Ni*CAR | *Nocardia iowensis* | Q6RKB1.1 | 128.4 | 63 |
| *No*CAR | *Nocardia otitidiscaviarum* | WP_029928026.1 | 126.5 | 59 |
| *Tp*CAR | *Tsukamurella paurometabola* | WP_013126039.1 | 118.4 | 47 |
| *Sr*CAR | *Segniliparus rotundus DSM 44985* | WP_013138593.1 | 128.1 | 57 |
| *Mm*CAR | *Mycobacterium marinum* | WP_012393886.1 | 127.8 | 100 |
| *Mc*CAR | *Mycolicibacterium*  *chlorophenolicum* | WP_048469799.1 | 126.8 | 70 |
| *Msp*CAR | *Mycobacterium sp.JLS* | WP_011855500.1 | 127.7 | 69 |
| *Tv*CAR | *Trametes versicolor* | XP_008043822.1 | 118.2 | 28 |
| *Mn*CAR | *Mycolicibacterium*  *neoaurum* | WP_019510583.1 | 123.8 | 66 |

^a^ The sequence identity values are calculated relative to *Mm*CAR, which is set as 100%.

1.2 Multiple sequence alignments

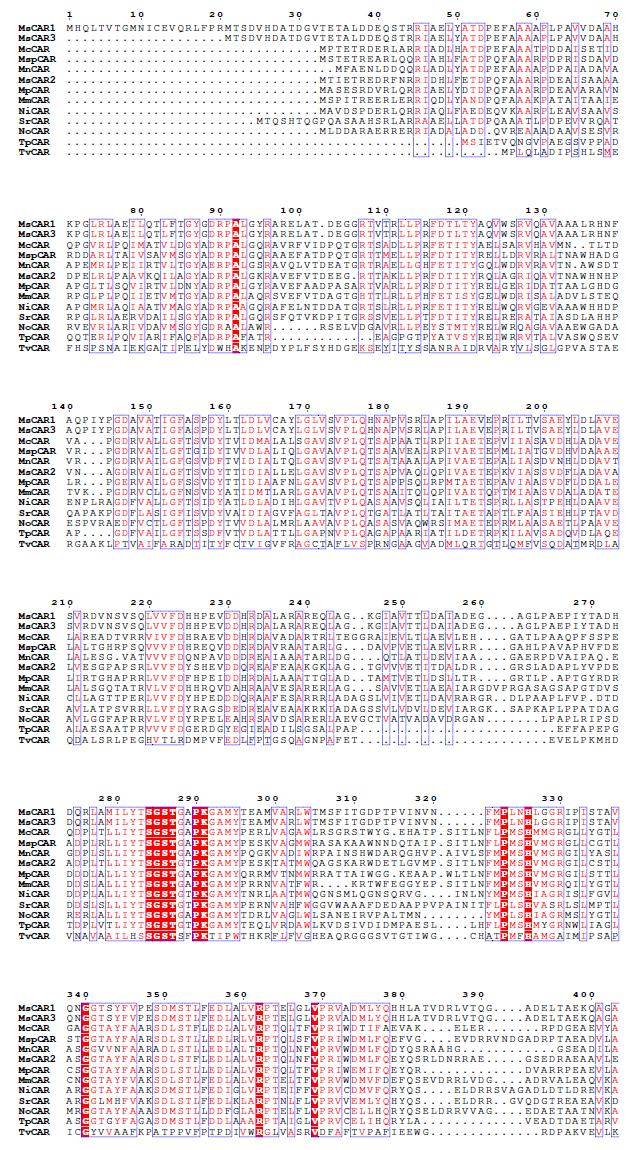

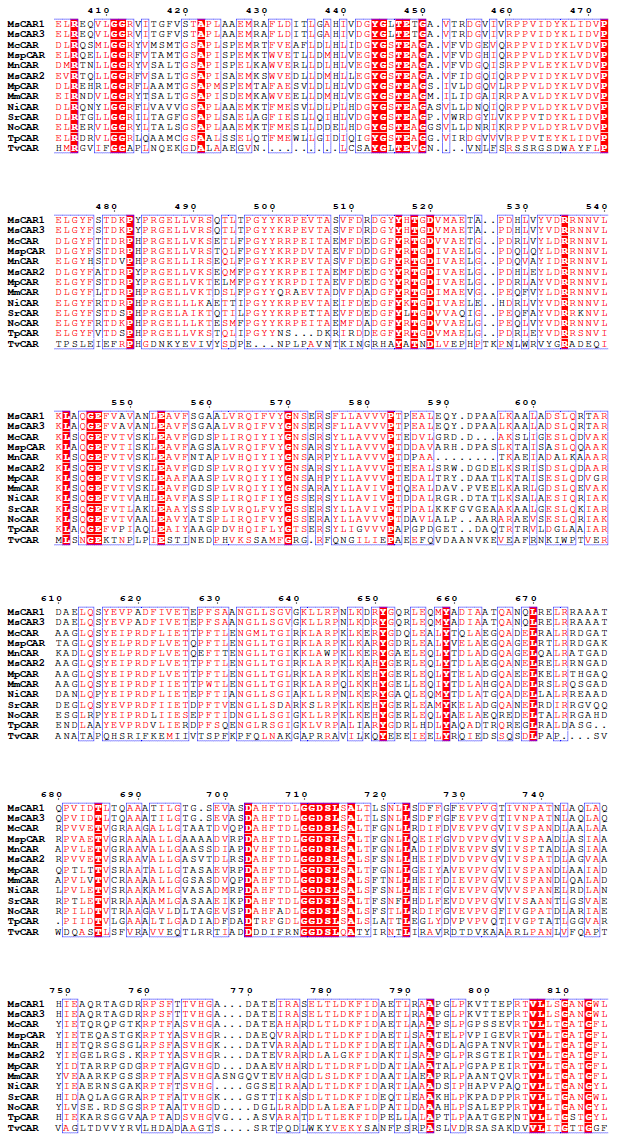

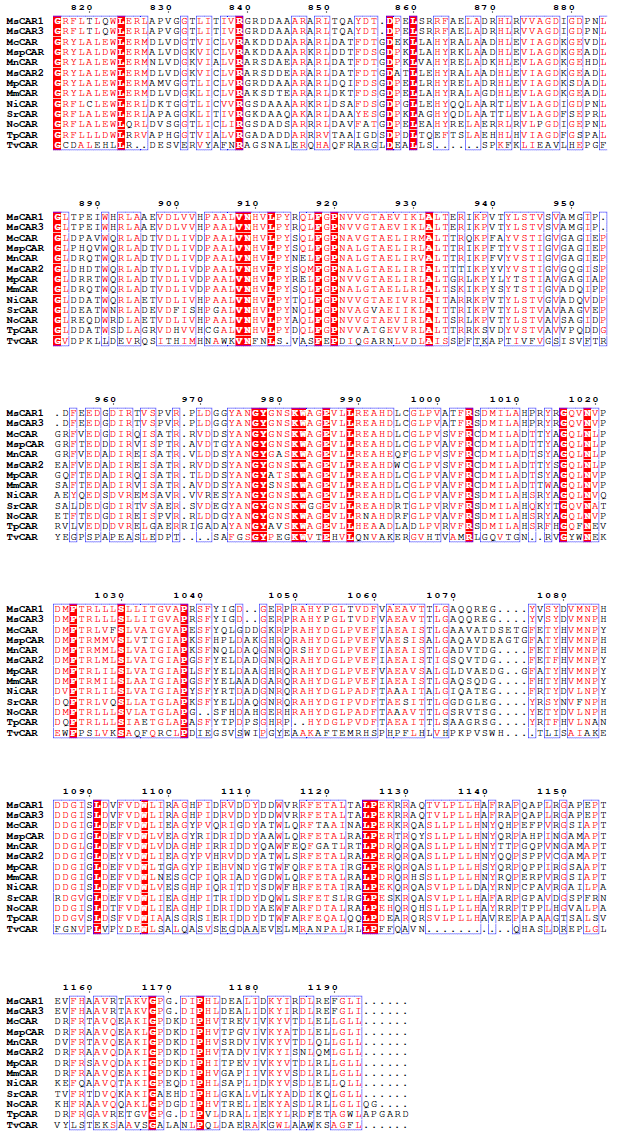

**Figure S1.** Multiple sequence alignment of the CARs used in this study. The residues in each column of the alignment are color-coded according to the percentage of equivalent residues in that column. Corresponding sources and GenBank accession numbers are given in Table S1. Multiple alignments were performed using CLUSTALW (https://www.genome.jp/tools-bin/clustalw) and displayed using ESPrit (<http://espript.ibcp.fr>).

1.3 SDS-PAGE analysis

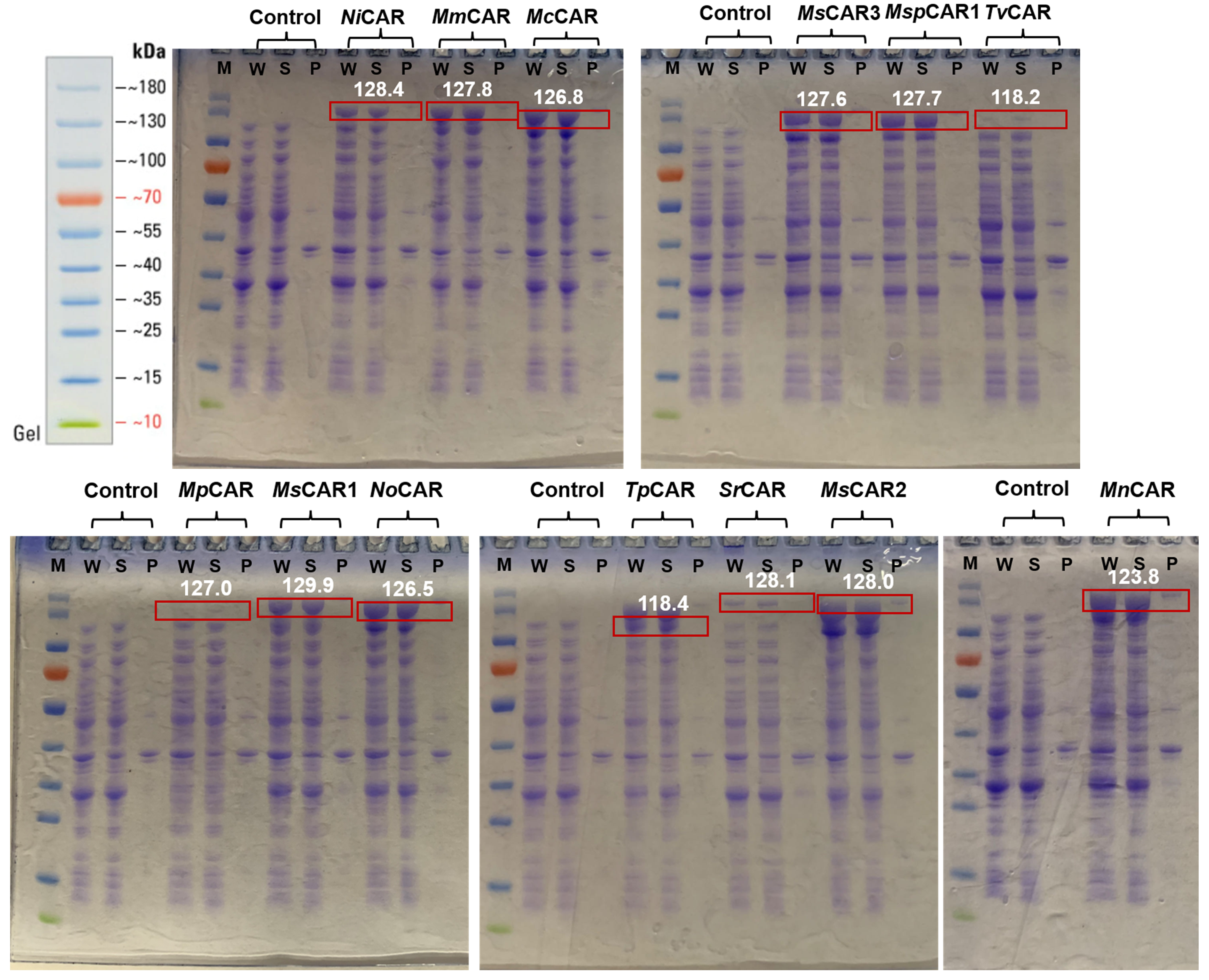

**Figure S2.** SDS-PAGE analysis of CAR expression and solubility. Lane M, protein molecular weight; lane W, whole cell lysate; lane S, soluble fraction; lane P, precipitate (insoluble fraction). The control corresponds to *E. coli* BL21 (DE3) harboring the pRSFDuet-1-Sfp plasmid without a CAR expression construct. Red boxes indicate the band corresponding to the heterologously expressed protein with the expected molecular masses (kDa) indicated in white.

**2. Transferability of the optimized reaction conditions across different CARs**

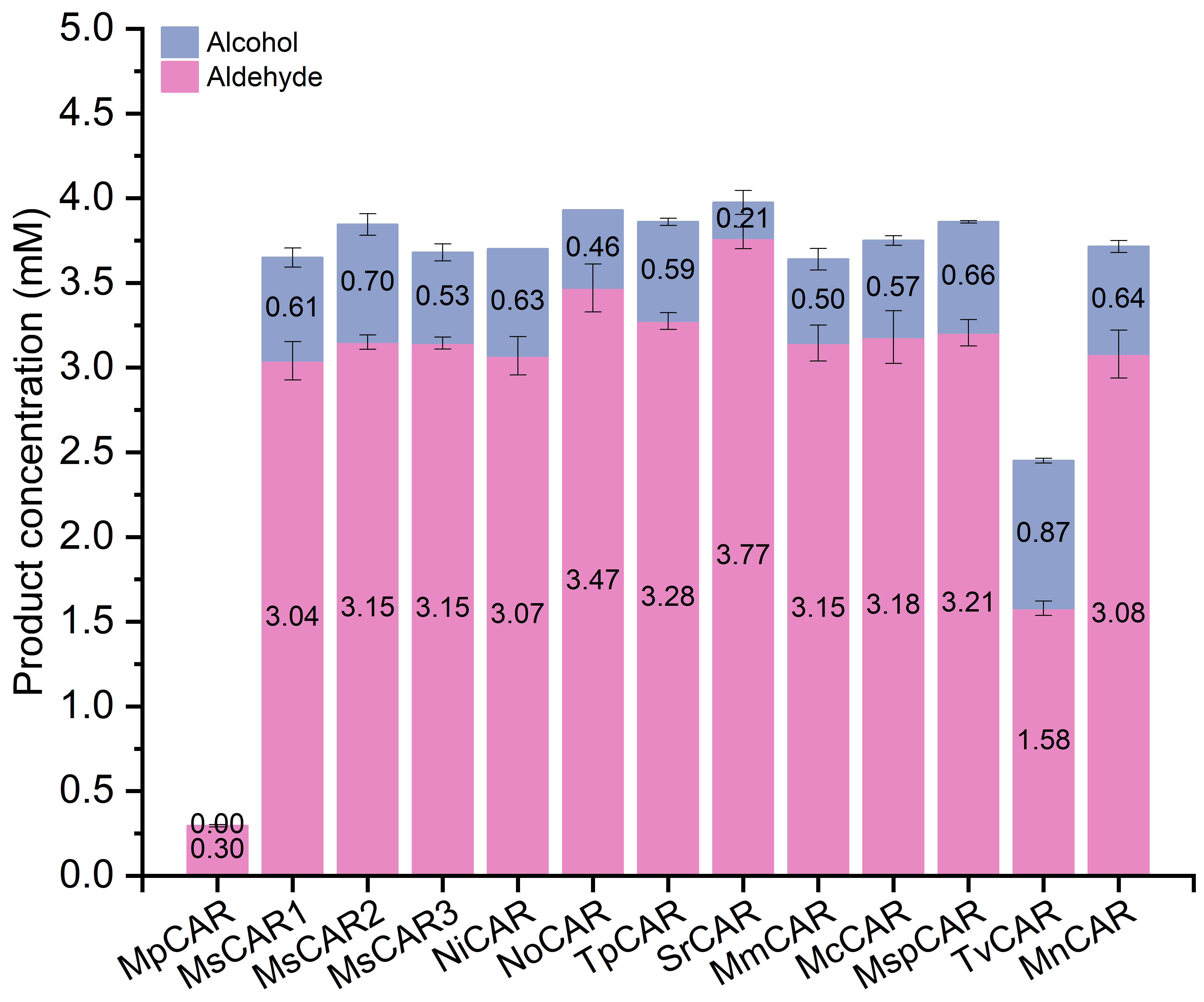

**Figure S3.** Evaluation of the optimized reaction conditions across a panel of CARs. Aldehyde and alcohol production from Z9-14:COOH by the indicated CARs under the optimized biphasic reaction conditions. The biphasic reaction system consisted of 0.5 mL aqueous phase and 0.2 mL *n*-decane as the organic phase (0.7 mL total volume). The aqueous phase contained NaPi buffer (50 mM, pH 7.5), substrate (5 mM), 450 μL crude lysate (derived from 8 mL induced *E. coli* culture with OD₆₀₀ = 3.4, resuspended in 2 mL buffer after harvesting wet cell pellet, corresponding to 6.12 mg wet cell pellet equivalent), DMSO (0.5%, v/v), NADPH (30 mM), ATP (5 mM) and MgCl₂ (30 mM). Reactions were incubated at 30 °C with shaking at 1,000 rpm for 2 h. Product concentrations were determined by GC-FID. Data are presented as mean ± SEM (n= 3 replicates).

**3. Extended substrate scope of *Sr*CAR under varied reaction conditions**

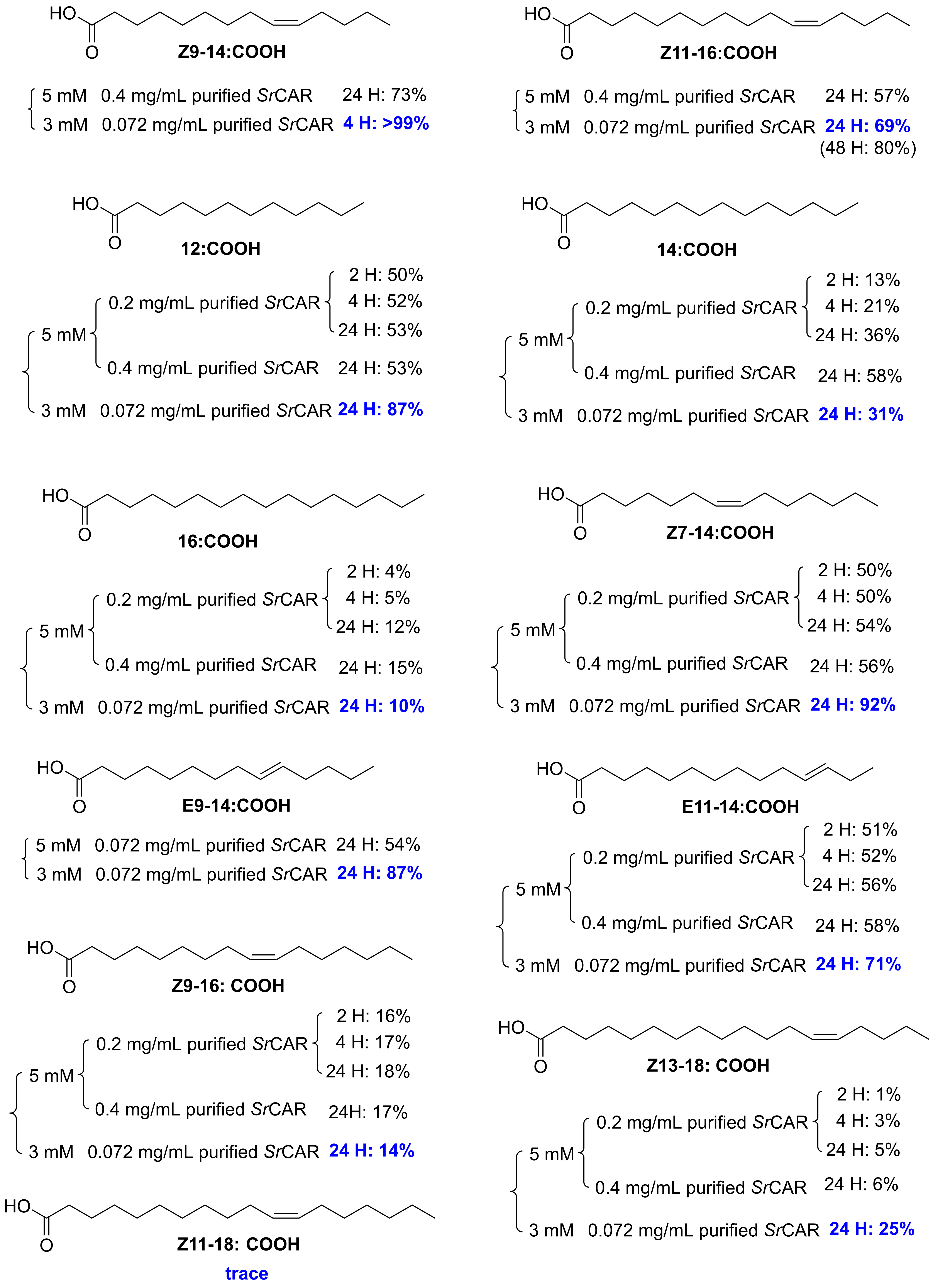

**Figure S4**. Substrate scope of purified *Sr*CAR toward long-chain fatty acids under various reaction conditions. For each substrate, reactions were performed at concentrations of 3 mM and 5 mM, with *Sr*CAR loadings of 0.072, 0.2, or 0.4 mg/mL, over the indicated reaction times. All reactions were conducted in a biphasic system consisting of 0.5 mL NaPi buffer (50 mM, pH 7.5) and 0.2 mL *n*-decane, supplemented with NADPH (30 mM), ATP (5 mM), MgCl₂ (30 mM), and DMSO (0.5%, v/v), at 30 °C and 1000 rpm. Yields highlighted in blue correspond to the conditions selected for the substrate scope table presented in the main text (Figure 5). Yields were calculated as (aldehyde produced / initial substrate) × 100%, as determined by GC-FID.
